# High accuracy sound elevation localization behavior in pallid bats, *Antrozous pallidus*

**DOI:** 10.64898/2026.12.02.770930

**Authors:** Katrina E. Deane, Dustin Brewton, Stephen Brookshire, Khaleel A. Razak

**Affiliations:** Department of Psychology, University of California, Riverside; Department of Evolution, Ecology, and Organismal Biology, University of California, Riverside; Graduate Neuroscience Program, University of California, Riverside

**Keywords:** Elevation localization, pallid bat, computational maps, auditory cortex, gleaning bat, spatial tuning

## Abstract

Sound localization is a primary function of auditory systems across taxa. While much has been characterized about azimuth localization, less is known about elevation localization. The pallid bat (*Antrozous pallidus*), a surface gleaner, is a useful model system to study mammalian sound localization mechanisms. Their azimuth localization acuity is on par with humans and barn owls at the midline and superior at eccentric angles. Here we demonstrate high elevation localization accuracy. A previous study of spatial receptive fields in the prey-generated noise-selective region (NSR) of the pallid bat auditory cortex, revealed that high-elevation sounds activated most of the NSR while low-elevation sounds activated only the low-frequency tonotopic areas. We therefore predicted that when low pass noise was presented instead of broad-band noise (BBN), elevation localization accuracy would decrease with an underestimation at higher elevations. We present behavioral evidence confirming this prediction. Performance accuracy with high pass noise is relatively similar to BBN, suggesting that the spectral cues for accurate elevation localization resides in the 20-30 kHz frequency band for the pallid bat. By demonstrating that spectral manipulations systematically disrupt localization performance, these findings validate the functional role of tonotopically anchored cortical maps in vertical sound processing.

## Introduction

A fundamental function of auditory systems across taxa is sound localization. Unlike visual and tactile localization, the auditory system does not represent spatial location information directly at the sensory receptor level. Sound locations are computationally extracted from binaural and monaural spectral cues in the central auditory system. Thus, sound localization provides an avenue to understand how neural circuits perform computations to extract cues that are not available at the sensory periphery. The primary auditory cortex (A1) is necessary for sound localization behaviors (Bizley et al., 2007; King et al., 2007; Nodal et al., 2010; Smith et al., 2004), with a population level representation of locations, rather than a one-to-one space map (Razak, 2012; Stecker et al., 2005; Stecker & Middlebrooks, 2003; Undurraga et al., 2024). As most sound localization studies have focused on azimuth, relatively less is known about neural mechanisms of elevation localization. However, elevation, like azimuth, is likely represented via broad population rate-slope or opponent channel codes rather than dedicated spatial tuning peaks (Młynarski, 2015; Razak, 2011; Stecker et al., 2005; Town et al., 2017), but few data-driven models exist to explain population level elevation representation in A1. In this study, we present data that indicates the pallid bat, *Antrozous pallidus*, shows high accuracy elevation localization behavior for broadband noise and that localization following spectral manipulation of stimuli lends support to a proposed population code for elevation localization (Razak, 2016; Razak et al., 2015). The pallid bat is a surface gleaner. Similar to the barn owl, the pallid bat listens to prey-generated noise (e.g., walking, rustling, 5-30 kHz spectral energy) to localize and hunt terrestrial prey within a 1° angular resolution tested in free flight conditions (Fuzessery et al., 1993). It reserves high frequency echolocation (30-60 kHz FM sweeps) for obstacle avoidance and orientation. Accurate 2D sound localization of prey on the ground while in flight is key for survival in this species. With head position control, we have shown previously that the pallid bat exhibits azimuth localization acuity on par with humans and barn owls in midline locations, and a superior performance compared to other tested vertebrates in more eccentric azimuth angles (Brewton et al., 2018). However, elevation localization behaviors have not been studied in the pallid bat and is the first goal of the present study.

The second major goal of this study was to compare pallid bat elevation localization performance using broadband, high-pass and low-pass noise (BBN 5-30 kHz, HP 20-30 kHz, LP 5-20 kHz). Using electrophysiological recordings from the tonotopic primary auditory cortex (A1) of pallid bats, we have shown a region (called ‘noise selective region’, NSR) that is selective for BBN in the 5-30 kHz frequency range (Razak, 2011, 2016; Razak & Fuzessery, 2002). Recordings of 2D spatial receptive fields of neurons in the NSR suggested that elevation representation may use a population level representation in which the cortical extent of activity varies with elevation. Low-elevation noise activated the low-frequency areas of the NSR and high elevation noise activated most of the tonotopic axis (Razak et al., 2015). Therefore, as sound moves from low to high elevations, the extent of activity within the NSR is increased. This model makes specific predictions of errors when HP and LP noise are used in comparison to BBN. Presenting LP noise would cause pallid bat performance to drop at higher elevations. Specifically, the bat will underestimate elevations as high-frequencies are filtered out from the 5-30 kHz noise. This model is consistent with human and animal psychophysics work that indicate a relationship between spectral composition of sounds and elevation localization performance, relating to cues available through spatially-dependent spectral filtering provided by the head, pinna and tragus (Blauert 1969; Butler and Planert, 1976; Musicant and Butler 1984; Aytekin et al., 2004; Carlile & King, 1994; Fuzessery, 1986; 1996; Lawrence & Simmons, 1982). In humans, HP noise allows for better sound localization performance than LP noise at higher elevations when presented in the medial vertical plane (Butler & Humanski, 1992). We tested this prediction in pallid bats as the second aim.

We show that the pallid bat localizes in the elevation plane with remarkable accuracy across all but the extreme eccentric locations tested, and that such accuracy requires the sound to include the 20-30 kHz frequency range. Errors in LP noise localization provide support for the cortical elevation representation model that depends on relative extent of activity across the tonotopic map in the NSR of A1 (Razak et al., 2015).

## Results

### Pallid bats show high accuracy localization for BBN across elevations

Bats showed high accuracy performance for 5-30 kHz BBN across all elevation angles. Bat head position was checked via video at the start of randomly selected trials (Figure 1C) and was consistently within 10 degrees, perpendicular to the midline speaker. Figure 2 shows data from two example pallid bats that illustrate the range of localization behaviors. The first had very few errors in localizing BBN (Figure 2A-B) while the second bat had more errors but still responded within one or two adjacent speakers when incorrect (Figure 2E-F). Altogether, bats were near 100% accurate for the three middle elevation speakers, with performance falling off to ∼80% accuracy at the highest and lowest elevation speakers (Figure 2I). The heatmap (Figure 2J) shows that even when bats chose the wrong speaker at extreme elevations, they were mostly off by 1 speaker. These data show remarkable elevation localization accuracy in pallid bats for BBN, even at more eccentric locations.

**Figure 1.**
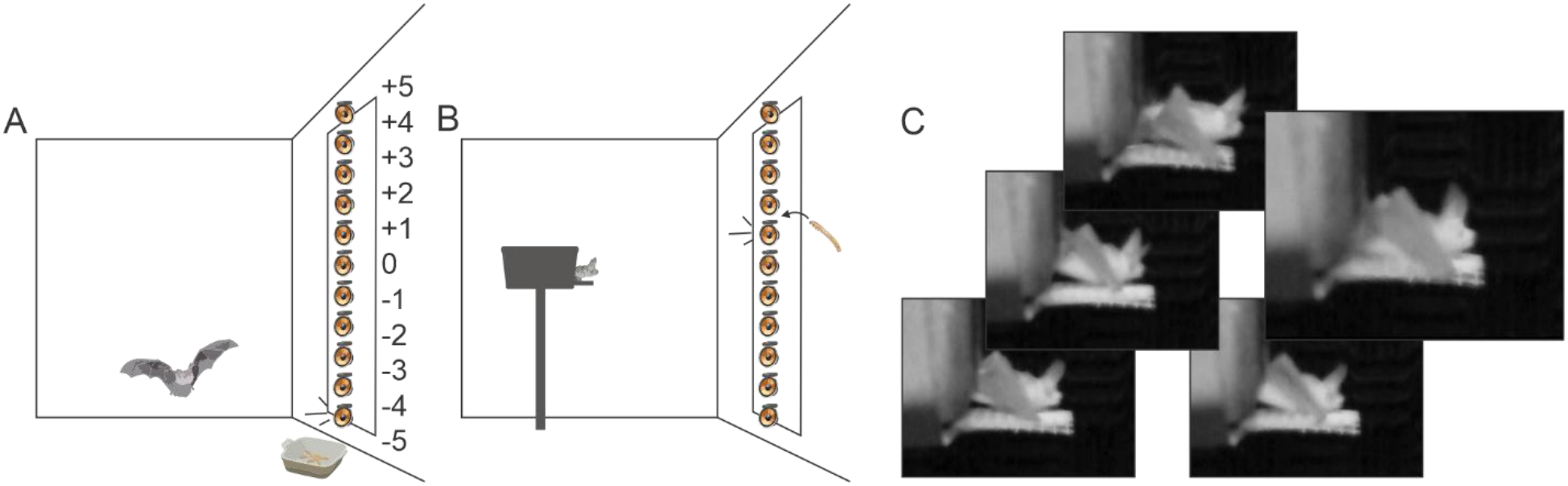
Schematic of elevation array setup and bat position. **A**. Eleven speakers, 8” apart, were arranged on a vertical wooden frame and pointed directly at a platform 50” away and 55” from the floor. Speaker 0 was even with this platform, speaker locations indicated to the right. Training consisted of habituating the bats to eating in the behavior room in conjunction with noise bursts being played. **B.** The testing phase had the bat enter a box in the center of the room facing the speaker array and exiting onto the starting platform. Once there, the stimulus would be played at one speaker position and the bat would take off and land on a platform directly above the speaker it chose. Correct responses were rewarded with mealworms. **C.** Example frames of bat position at onset of stimuli presentation.

**Figure 2.**
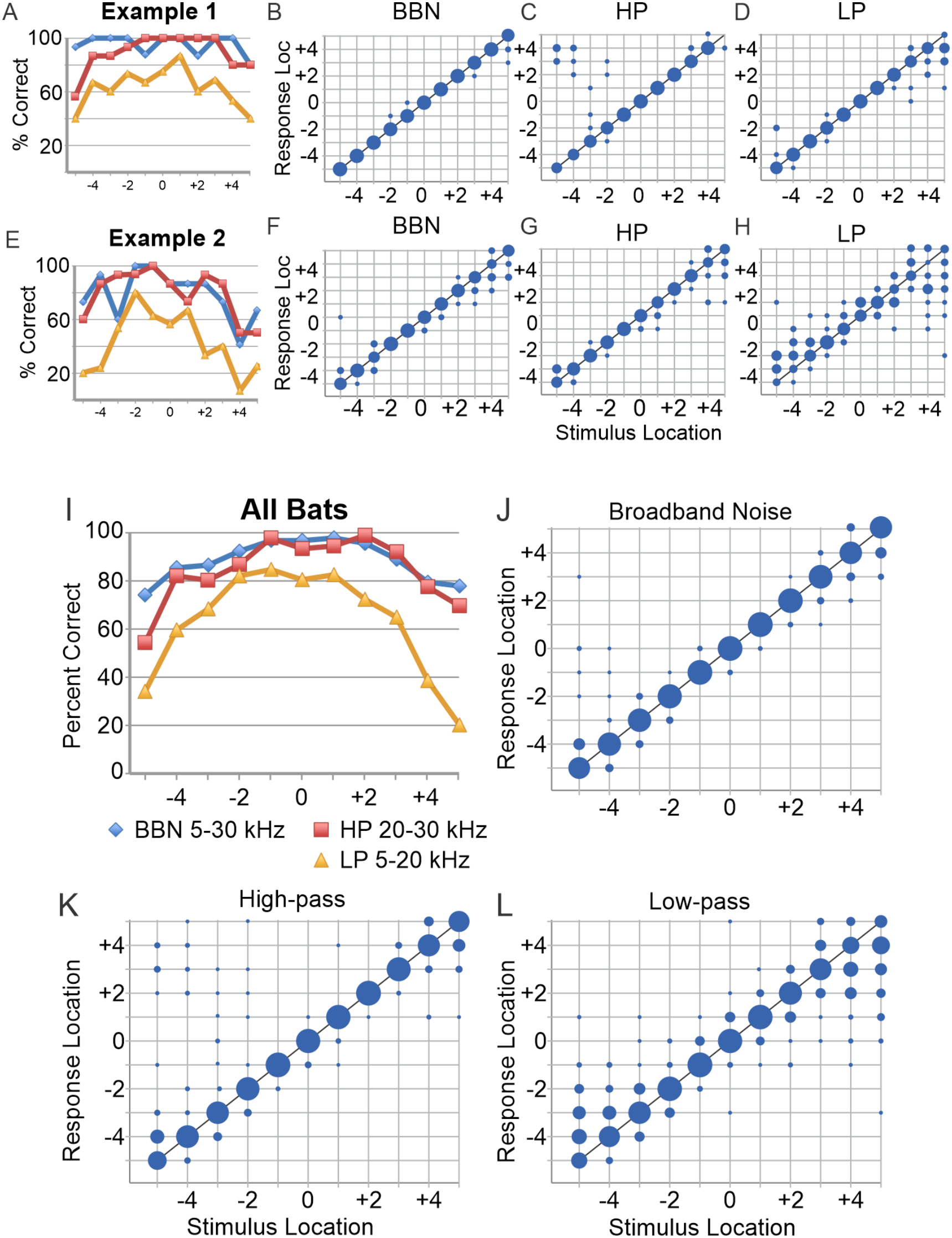
Behavioral performance of pallid bats in the elevation task. Illustrative data from bat 1 and bat 2 in are shown in panels **A-D** and **H-K**, respectively; all bat behavioral outcomes combined in panels **I-L**. **A, E, I.** Percent correct at each speaker position for BBN, HP, and LP stimuli. **B, F, J.** Bubble heatmap of response location across each speaker stimulus location for BBN, **C, G, K.** HP, and **D, H, L.** LP stimuli. The larger the bubble, the greater number of responses at that location. Note in example 1, low elevation stimulus locations sometimes elicited high elevation response locations for the HP stimulus.

To determine the effects of spectral manipulation on elevation localization, we presented narrowband noise of 5-20 kHz as low pass (LP) and 20-30 kHz as high pass (HP) stimuli. In general, bats performed worse for LP than HP elevation localization with some individual variability. Example bat 1 was one of two bats that showed an elevation reversal error, where when HP stimuli were presented at low elevation speakers, bats responded to high elevation speakers of similar distance from the midline (Figure 2C). Both bats that made these errors also accurately localized low elevation speakers on other HP trials and for BBN and LP stimuli. Example bat 2 had a similar level of errors in response to HP trials (Figure 2G). Overall, LP stimuli reduced the number of correct responses across speaker locations for both example bats (Figure 2D, H). Localization errors in HP and LP conditions remained consistent throughout testing within individual bats. That is, testing took ∼25 days (∼20 trials a day for 495 trials) and errors were consistent between the first and last days’ trials. Across all bats, the average amount of correct trials for the HP stimuli was close to 100% for the three middle speakers and between 50-80% at extreme elevations while the average for LP stimuli was between ∼80% for the middle and as low as 20% at extreme elevations (Figure 2I, K-L).

### LP localization errors exacerbated at high elevations

To analyze our response location behavioral outcomes, we measured three features: accuracy, precision, and percent correct, for each bat at each target location across each stimulus type and we calculated two-way ANOVA (speaker location and stimulus type; Figure 3, Table 1). Accuracy (Figure 3A), calculated as mean distance from target, was our primary metric for the direction of error of response and therefore, had significant main effects for speaker location and stimulus and a significant interaction between them. Precision (Figure 3B), which is independent of correct response location, had significant main effects of speaker location and stimulus but no interaction. This was also true for the percentage of correct trials (Figure 3C), which is also direction agnostic. For all but the extreme eccentric speaker locations, the pallid bat shows highly accurate and precise localization in elevation when tested with BBN and HP noise.

**Figure 3.**
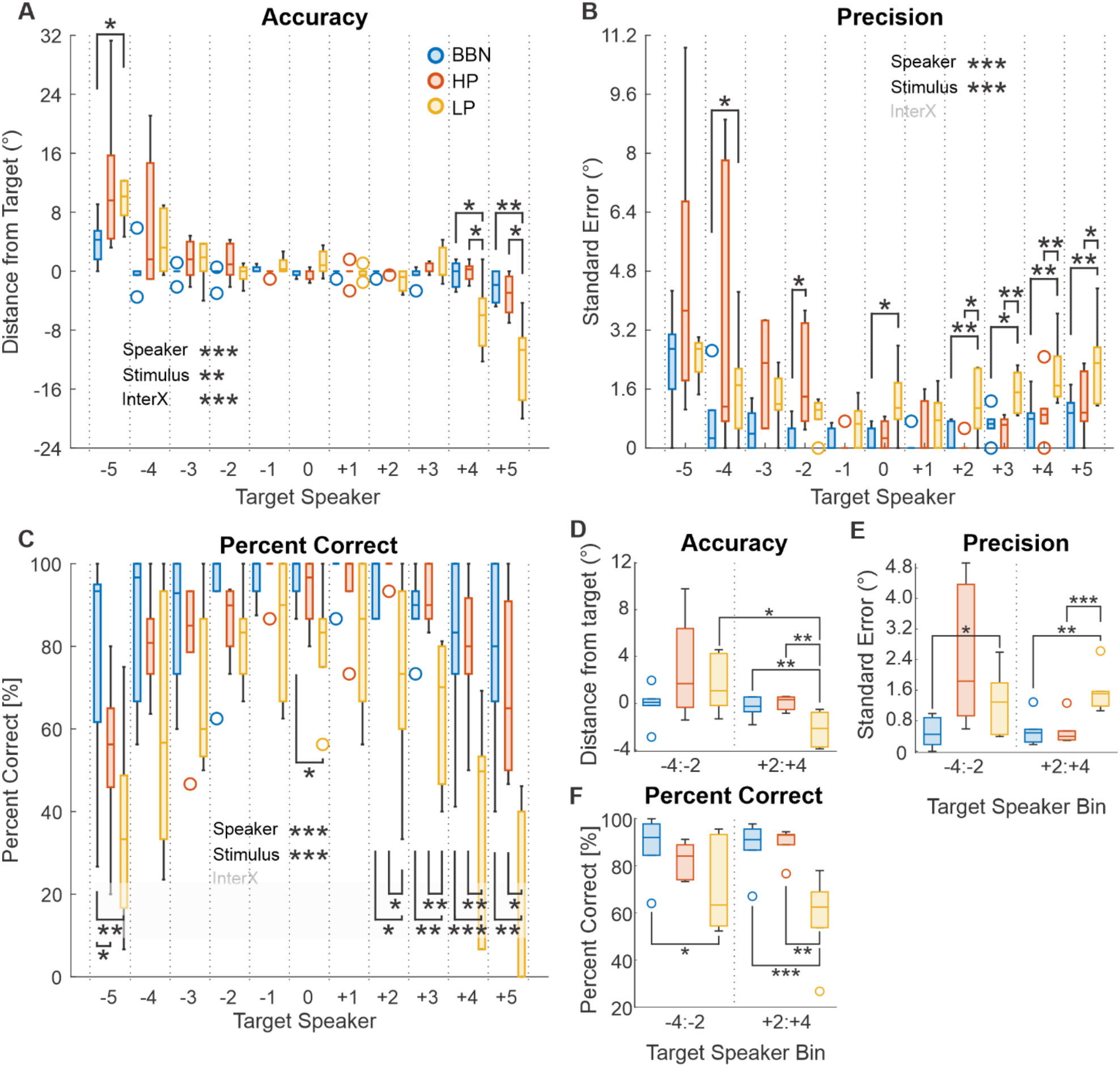
Comparisons across stimuli type and individual or binned speaker location. For each stimuli type across speaker locations, we measured **A.** accuracy (mean distance from target), **B.** precision (standard error of mean response speaker), and **C.** percent correct trials. Two-Way ANOVAs were run on factors stimulus type and speaker location, results are displayed in in Table 1. Post-hoc Student’s t tests were run at each speaker location across stimuli types, displayed here and in Table 2 (p<0.05 = *, <0.01 = **, <0.001 = ***). Speakers were then binned into low (-4:-2) and high (+2:+4) elevations for each metric in **D, E, F** with Student’s t test results overlaid and in Table 2.

**Table 1.** Stats output for Two-way ANOVA for factors stimuli type and speaker location for accuracy, precision, percent correct, and degree of error of behavioral responses.

| **Accuracy** |  |  |  |  |
|  | p | df | Mean squares | F |
|---|---|---|---|---|
| speaker | 2.87E-24 | 10 | 3.54 | 20.48 |
| stim | 0.008 | 2 | 0.85 | 4.94 |
| interaction | 2.35E-05 | 20 | 0.55 | 3.18 |
| **Precision** |  |  |  |  |
|  | p | df | Mean squares | F |
| speaker | 9.50E-09 | 10 | 0.25 | 6.74 |
| stim | 0.0002 | 2 | 0.33 | 8.81 |
| interaction | 0.44 | 20 | 0.04 | 1.02 |
| **Percent Correct** |  |  |  |  |
|  | p | df | Mean squares | F |
| speaker | 1.74E-14 | 10 | 3665.82 | 11.21 |
| stim | 1.50E-13 | 2 | 11623.18 | 35.54 |
| interaction | 0.28 | 20 | 386.26 | 1.18 |

**Table 2.** Stats output for all post hoc comparisons for accuracy, precision, percent correct, and degree of error of behavioral responses. Test statistics shown are Student’s t test p value, where p < 0.05 = *, p < 0.01 = **, p < p < 0.01 = **, Cohen’s d effect size where d > 0.2 = small, d > 0.5 = medium, d > 0.8 = large, d > 1.2 = very large, d > 2.0 = huge.

|  |  | Accuracy |  | Precision |  | Percent Correct |  |
| Speaker | Comparison | p | d | p | d | p | d |
|---|---|---|---|---|---|---|---|
| -5 | BBN v HP | 0.25 | -0.95 | 0.37 | -0.77 | **0.04** | **0.89** |
|  | BBN v LP | **0.02** | **-1.72** | 0.92 | -0.08 | **0.01** | **1.51** |
|  | HP v LP | 0.74 | 0.28 | 0.27 | 0.78 | 0.18 | 0.81 |
| -4 | BBN v HP | 0.20 | -0.83 | 0.22 | -0.89 | 0.67 | 0.31 |
|  | BBN v LP | 0.07 | -1.00 | **0.02** | **-0.80** | 0.06 | 0.97 |
|  | HP v LP | 0.68 | 0.31 | 0.49 | 0.52 | 0.27 | 0.84 |
| -3 | BBN v HP | 0.11 | -0.84 | 0.06 | -1.55 | 0.51 | 0.36 |
|  | BBN v LP | 0.19 | -0.62 | 0.09 | -1.08 | 0.07 | 0.98 |
|  | HP v LP | 0.80 | 0.13 | 0.34 | 0.76 | 0.29 | 0.63 |
| -2 | BBN v HP | 0.08 | -0.81 | **0.04** | **-1.55** | 0.16 | 0.49 |
|  | BBN v LP | 0.87 | -0.04 | 0.05 | -1.43 | 0.08 | 0.77 |
|  | HP v LP | 0.20 | 0.77 | 0.20 | 0.91 | 0.37 | 0.44 |
| -1 | BBN v HP | 0.09 | 1.01 | 0.70 | 0.27 | 0.79 | -0.18 |
|  | BBN v LP | 0.20 | -0.64 | 0.19 | -0.92 | 0.12 | 0.97 |
|  | HP v LP | 0.09 | -1.16 | 0.12 | -1.11 | 0.15 | 1.05 |
| 0 | BBN v HP | 0.79 | 0.14 | 0.50 | -0.39 | 0.41 | 0.47 |
|  | BBN v LP | 0.17 | -1.09 | **0.03** | **-1.47** | **0.01** | **1.43** |
|  | HP v LP | 0.12 | -1.09 | 0.11 | -1.24 | 0.09 | 1.05 |
| +1 | BBN v HP | 1.00 | 0.00 | 0.23 | -0.63 | 0.20 | 0.39 |
|  | BBN v LP | 0.96 | -0.02 | 0.07 | -1.18 | 0.07 | 1.14 |
|  | HP v LP | 0.98 | -0.01 | 0.48 | -0.38 | 0.14 | 0.80 |
| +2 | BBN v HP | 0.70 | -0.26 | 0.23 | 0.51 | 0.20 | -0.64 |
|  | BBN v LP | 0.08 | 1.04 | **0.01** | **-1.37** | **0.03** | **1.32** |
|  | HP v LP | 0.07 | 1.17 | **0.02** | **-1.71** | **0.03** | **1.56** |
| +3 | BBN v HP | 0.22 | -0.79 | 0.26 | 0.39 | 0.40 | -0.34 |
|  | BBN v LP | 0.43 | -0.61 | **0.01** | **-1.69** | **0.01** | **1.75** |
|  | HP v LP | 0.71 | -0.22 | **0.001** | **-2.03** | **0.004** | **2.03** |
| +4 | BBN v HP | 0.43 | -0.22 | 0.34 | -0.37 | 0.86 | 0.05 |
|  | BBN v LP | **0.02** | **1.55** | **0.004** | **-1.63** | **0.001** | **1.69** |
|  | HP v LP | **0.02** | **1.68** | **0.01** | **-1.19** | **0.003** | **1.80** |
| +5 | BBN v HP | 0.36 | 0.43 | 0.37 | -0.46 | 0.41 | 0.35 |
|  | BBN v LP | **0.002** | **2.29** | **0.00** | **-1.59** | **0.002** | **2.69** |
|  | HP v LP | **0.01** | **1.95** | **0.04** | **-1.13** | **0.02** | **2.24** |
| -4:+5 | BBN v HP | 0.15 | -0.65 | 0.06 | -1.69 | 0.16 | 0.37 |
|  | BBN v LP | 0.06 | 0.76 | **0.00** | **-2.11** | **0.001** | **2.04** |
|  | HP v LP | 0.06 | 1.13 | 0.53 | -0.51 | **0.01** | **1.96** |
| -4:-2 | BBN v HP | 0.12 | -0.94 | 0.09 | -1.42 | 0.31 | 0.54 |
|  | BBN v LP | 0.07 | -0.82 | **0.03** | **-1.23** | **0.03** | **1.09** |
|  | HP v LP | 0.57 | 0.40 | 0.35 | 0.77 | 0.24 | 0.84 |
| +2:+4 | BBN v HP | 0.08 | -0.52 | 0.85 | 0.04 | 0.47 | -0.18 |
|  | BBN v LP | **0.01** | **1.58** | **0.001** | **-2.14** | **0.0002** | **2.00** |
|  | HP v LP | **0.003** | **2.07** | **0.0004** | **-2.22** | **0.001** | **2.33** |
| -4:-2 v +2:+4 | BBN | 0.68 | 0.19 | 0.78 | -0.13 | 0.97 | 0.01 |
|  | HP | 0.13 | 0.94 | 0.08 | 1.39 | 0.19 | -1.02 |
|  | LP | **0.02** | **1.91** | 0.44 | -0.39 | 0.12 | 0.63 |
|  |  | Normalized Accuracy |  |  |  |  |  |
| -4:+5 | HP v LP | **0.03** | **1.84** |  |  |  |  |

Post hoc comparisons between stimulus type were run at every speaker location (Table 2). Mean response accuracy (Figure 3A) was found to be significantly different only at the extreme elevations, between BBN and LP at speakers -5, +4 and +5, and between HP and LP at speakers +4 and +5. No differences in accuracy were found between BBN and HP. Precision had a wider spread of significant differences (Figure 3B). Here we found one significant difference between BBN and HP at speaker -2. BBN and LP were significantly different across speakers -4, 0, and +2 to +5, while HP and LP are significantly different only at higher elevations from +2 to +5. For percent-correct trials (Figure 3C), BBN is significantly different from HP and LP at speaker -5, and from LP at speaker 0. BBN and HP are significantly different from LP again at speakers +2 to +5. Altogether this indicates very few granular differences between HP and BBN response and an exacerbation of localization error at higher elevations for LP compared to BBN stimuli, apparent in a greater number of high elevation speakers with significant differences and greater magnitudes of error in response to high speaker locations.

To explore this elevation discrepancy further, we binned low and high speakers for comparison. An important consideration observed at the setup is that the lowest speaker (-5 from the midline) presented a physical challenge for some bats as the drop from the starting platform to this speaker was quite steep. For example, one bat refused to land on speaker -5 but would look at it when a stimulus was presented there and consistently responded at speaker -4 and above. Therefore, to categorize these differences in terms of low vs high speaker elevations, we binned speakers -4 to -2 and +2 to +4 (Figure 3D-F). In terms of accuracy (Figure 3D), high and low elevation response to LP stimulus were significantly different. At the lower elevation there were no significant differences between stimuli, however in the high elevation, LP caused significantly lower accuracy compared to HP and BBN. In precision (Figure 3E) and percent correct (Figure 3F), there was a significant difference between BBN and LP responses for the low elevation (p < 0.05) and between LP and both BBN and HP for the high elevation speaker bin (p < 0.01). LP stimuli therefore caused a drop in localization performance compared to BBN for low and high speaker elevations, but the difference at high elevation was again exacerbated. Additionally, when we compared stimuli within a speaker bin of -4 to +5 (excluding only the lowest speaker), there was no difference between groups in accuracy (not shown). However, when we normalized accuracy for each bat by dividing their HP and LP responses by their BBN response mean, HP and LP responses were also significantly different for the full speaker array (Table 2, p < 0.03 d = 1.84). This result indicates that performance dropped consistently for LP stimuli across bats regardless of overall accuracy level per subject.

### Hesitation increases for HP stimuli presentation

Qualitatively observed behavior of bats offers some insights that are not immediately present in the data. Trials were counted in the dataset when the bats landed on a speaker platform. All bats gained a level of confidence with the task that was evident in their behavior: they would learn to fly back into the box themselves to reset for the next trial rather than waiting to be caught, run to the platform and take off immediately upon stimulus presentation, and fly directly to the response speaker of their choice. An interesting phenomenon was observed for HP stimuli, where response accuracy remained high when trials were completed, but in many attempted trials, bats hesitated, avoided taking off, or flew away from the speakers rather than respond. Observation of bats during elevation reversal behavior to HP stimuli at low elevations (Figure 2C) was, interestingly, that high elevation speakers were approached with confidence when this happened. After this observation, the final two bats were tested on this metric, where trials that were not counted (the bat did not land on a speaker platform) were marked as making no selection (Figure 4). Bat 1 had a higher rate of no selections overall: ∼2% of BBN or LP stimuli presentations. This increased to 7.45% of HP stimuli presentations. Bat 2 had a lower rate of no selections, implying greater task confidence with 0% of BBN stimuli presentations and only <1% of LP stimuli presentations resulting in no selection. When HP stimuli were presented, the rate of no selections went up to 4%. These results indicate some hesitancy to approach HP noise in the two bats where this was quantified, consistent with anecdotal observations of previous bats. Further behavioral tests are needed for conclusive results, but this observation suggests that lower frequencies in the noise may be useful for the bat to detect the sound, with high frequencies facilitating localization.

**Figure 4.**
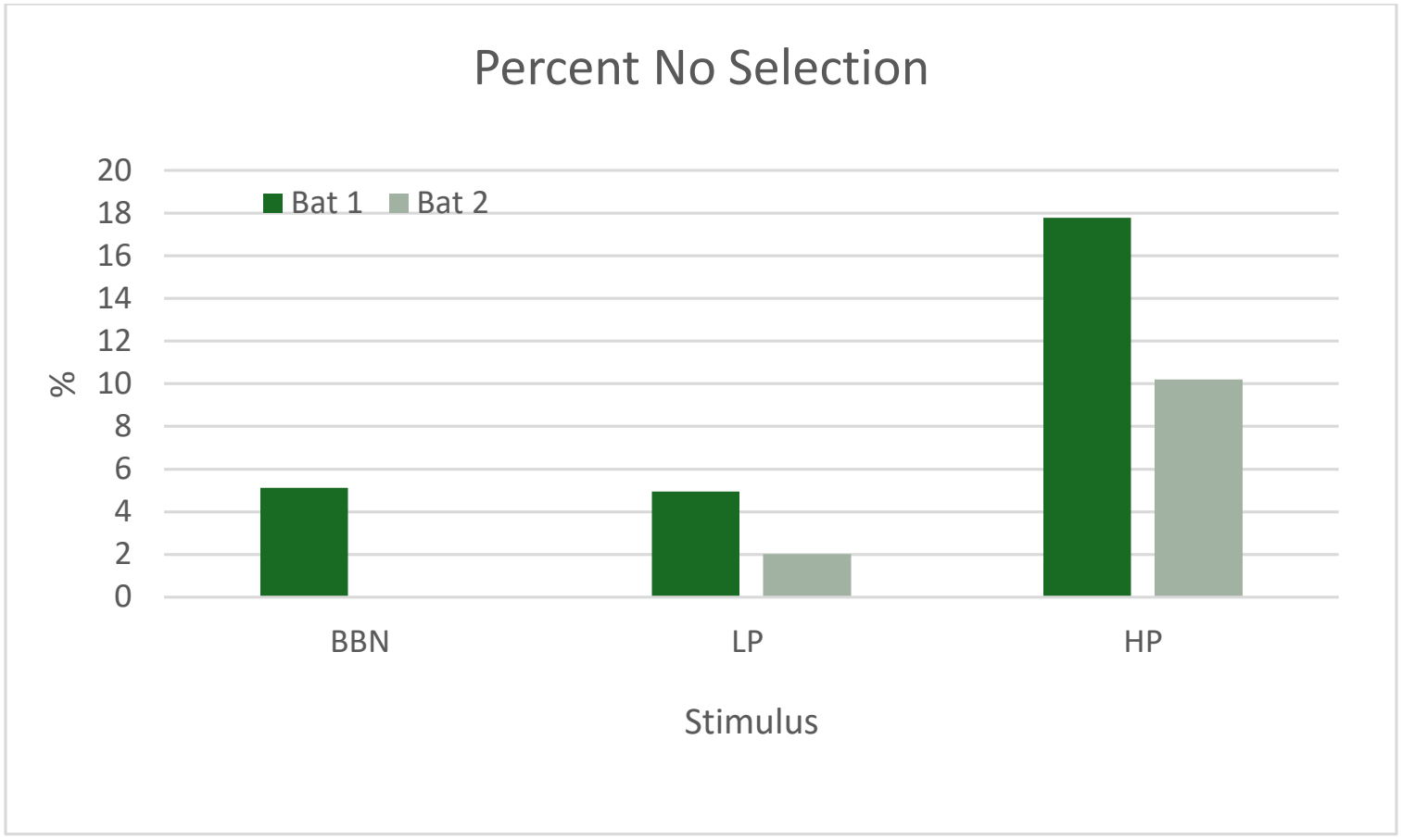
Hesitation for HP stimuli was higher than for LP or BBN. Percentage of stimuli presentations that ended in no selection for 2 bats for BBN, LP, and HP conditions, excluding speaker 1.

## Discussion

Pallid bats showed high accuracy and precision in elevation localization when broad-band noise (BBN, 5-30 kHz) was presented (Figure 2). While hesitancy to select speaker locations may have increased when high-pass noise (HP, 20-30 kHz) was presented (Figure 4), bats were able to localize at nearly the same performance level when trials were completed. However, localization performance dropped when low-pass noise (LP, 5-20 kHz) was presented (Figure 3), with greater errors at higher elevations. When low and high speakers were binned for comparison (Figure 3), precision and percent-correct trials were significantly worse in the LP condition. Accuracy was significantly worse in the LP condition only at the high speaker bin, and this was also significantly different than LP accuracy at the low speaker bin. Taken together, pallid bats show highly accurate elevation localization behaviors even for relatively short duration (200 ms) BBN and relatively more eccentric locations. However, removing higher frequencies from the noise stimulus reduced overall elevation localization accuracy, which was exacerbated at higher elevations.

This finding mirrors behavioral observations in other mammals. Human and animal psychophysics work indicate a strong relationship between spectral bandwidth of sounds and elevation localization performance, relating to cues available through spatially-dependent spectral filtering provided by the head, pinna, and tragus, known as the head related transfer function (HRTF; Aytekin et al., 2004; Carlile & King, 1994; Fuzessery, 1996; Heffner & Heffner, 1992; Lawrence & Simmons, 1982; Starch, 1908; Wightman & Kistler, 1989). Through its interaction with the higher frequencies of the incident sound wave, the pinna functions as a directionally dependent filter (Aytekin et al., 2004; Hebrank & Wright, 1974; Musicant & Butler, 1984; Shaw, 1982). In cats, broadband noise that includes mid- (5-18 kHz) and high-frequency (18-50 kHz) spectral cues is essential for vertical sound localization, with LP filtering causing more errors (Huang & May, 1996b, 1996a). In humans as well, the inclusion of frequencies above 3 kHz improves vertical midline localization (Butler & Humanski, 1992). That the pallid bat exhibits a similar breakdown at higher elevations with LP noise underscores a conserved mammalian reliance on high-frequency spectral cues for elevation localization.

The behavioral data from pallid bats aligns with predictions of our proposed model for how elevation locations are represented in A1 based on overlapping maps of binaural selectivity and frequency-dependent elevation selectivity (Razak, 2011; Razak et al., 2015). The primary auditory cortex (A1) is necessary for both azimuth (Smith et al., 2004) and elevation (Bizley et al., 2007) localization, but how 2D sound locations are represented in A1 is unclear. The noise selective region (NSR) is part of the pallid bat A1 as it is tonotopically organized, shows short latency tone/noise responses, and receives inputs from the ventral medial geniculate body (Razak et al., 2007; Razak, 2011, 2012; Razak et al., 2015; Razak & Fuzessery, 2002, 2007). NSR neurons tuned to higher characteristic frequencies (CFs) exhibit narrower elevation tuning and respond better to higher elevations. Neurons with low CFs responded across all elevations, creating a broad receptive field. Low CF neurons are predicted to respond relatively similarly regardless of elevation, while the higher frequency neurons are predicted to respond more at higher elevations. This suggests that for broadband (5-30 kHz) noise, the spread of activity across the NSR provides elevation information. For low elevation sounds, the low-CF neurons will respond more than high-CF neurons. As elevation increases, the area of activation is predicted to increase to include high-CF neurons. Based on this, we predicted that presenting LP noise during a sound elevation localization task would cause pallid bat localization performance to drop, especially at higher elevations, as found in this study. The low CF neurons may function primarily for sound detection and contribute to elevation localization, but the high CF neurons need to be activated for accuracy. The proposed NSR population code provides a population-level mechanism for elevation decoding. Rather than requiring a dedicated topographic space map, this differential recruitment across CF populations operates similarly to opponent channel and rate-slope population codes proposed in other mammalian auditory cortices (Młynarski, 2015; Stecker et al., 2005; Town et al., 2017). All three frameworks represent spatial location through relative population-wide response profiles across broadly tuned neural channels. However, because elevation relies more heavily on monaural spectral cues rather than binaural comparisons, the "channels" for elevation are organized across frequency bands rather than spatial hemifields as proposed for azimuth encoding in the opponent channel model. Broadband sounds activate both high- and low-CF populations to signal high elevations, whereas low-frequency sounds recruit only low-CF populations, effectively shifting the population activity profile across cortical space to signal elevation. The NSR model based on physiology and current behavior data is in essence an elevation-specific, tonotopically based rate-slope code suggesting that A1 uses parallel population-code mechanisms for both axes. How additional, higher order cortical regions extract and/or contribute to this information for spatial representation remains unclear. The use of passive hearing of prey-generated noise, the combination of behavioral accuracy in both azimuth and elevation localization, and well-characterized cortical responses and maps make the pallid bat a useful mammalian model system to examine cortical circuit mechanisms of 2D sound localization.

## Methods

### Animals

All experimental procedures used were approved by the University of California, Riverside Institutional Animal Care and Use Committee. Pallid bats (n=6, male and female) were netted in Arizona and housed in an 11 × 14 feet flight room at the University of California, Riverside. The room was maintained on a reversed 12-hour light/dark cycle. Bats involved in the experiments were paired and housed in standard mouse cages with *ad libitum* access to water. The bats were moved to a different room (13 W × 14 L × 9 H feet) for training and testing during their active period (night cycle). This anechoic (Sonex, 3 in foam) room contained the vertical speaker array on one wall. The bats were returned to the flight room and left overnight in their cages at the end of trials each day. A total of 6 bats were used for this study. Bats were fed only in the room where testing occurred for the duration of the experiments. Weights of the bats were monitored daily and maintained above 80% of the starting weight.

### Apparatus

Elevation localization testing was done at the azimuthal midline (midsagittal plane) of bats. The bat had to fly to the correct speaker to obtain the mealworm reward. Therefore, this was a localize and approach behavioral test. 11 speakers were placed on a vertical wooden frame covered with mesh. Speakers were 8 inches apart, pointing directly to a platform 50 inches away from the frame and 55 inches off the floor—vertically level with the 6^th^ speaker (speaker 0; Figure 1). Above each speaker (Fostex FT17H) was a wooden platform with a 1x1 inch indent where freshly killed worms were placed. All non-target locations contained dummy mealworms made of clay with similar dimensions as real worms to preclude possible echolocation of target worms. The platform from which bats took off was at the opening of a 10.5 L × 19 W × 8 L in box, secured on a stand in the middle of the room. The bat entered and exited the box through this opening. An infrared video camera (XA10 Professional, Canon) was mounted directly perpendicular to the opening in the box so as to observe the bat during take-off (Figure 1C). The recordings from this camera were used to confirm head position at sound presentation (see *Head Orientation Measurements*). All trials were recorded under infrared light illumination (IRLamp6; Bat Management IR Kit) and red-light illumination for the experimenter to observe the bats during all trials.

### Sound localization training

Bats were conditioned to associate noise bursts with food rewards. Pallid bats do not readily approach speakers generating noise (Barber et al., 2003). Therefore, a specific sequence of training was used on each bat. To begin, each bat fed on mealworms *ad libitum* for 60 minutes per day in the testing room, until they became comfortable enough to begin eating immediately. The bats could fly freely. After a few days, mealworms were then moved to the lowest speaker location from which a broadband noise (5–30 kHz, 200 ms noise) was repeated continuously at a rate of 1 Hz to orient them to a noise-mealworm association (Figure 1A). Bats were then placed in a standard mouse cage and fed mealworms in response to a hand-held clicker, which could be moved around to different locations where worms would be delivered. When bats demonstrated sound localization for this task, they were caught by hand-net and placed in the platform box and fed mealworms with clicks at the edge of the platform. This was done until the bat would comfortably sit on the platform and eat mealworms. Finally, mealworms were placed in speaker platforms and the clicker and noise bursts from the speaker would be used to train the bats to fly from the platform to the speaker. Eventually, the bats would readily localize the sound, move to the speaker, and obtain food reward (Figure 1B). Bats would also usually fly into the box without being caught between trials as they became comfortable with the task.

To ensure relatively consistent head positions at the time of sound presentation, bats were trained to walk into the box and then exit and pause on the platform (Figure 1C). This was accomplished by creating a barrier after their entry and removing it before sound presentation. Sound presentation only began when the bat emerged from the box and with their head facing forward. If they tried to approach a speaker or turned their heads off midline, the bats were given a brief time out before being allowed to try the task again. From this point, bats completed training when they could correctly approach the sound-producing speaker 5 times in a row for 3 consecutive days. Speaker position was pseudorandomized and 20-25 trials were done per day before bats were no longer hungry enough to be motivated.

### Stimulus and data collection protocol

The 200 ms broadband noise (BBN) was generated using Audacity software. To confirm signal fidelity over the course of the experiments, the frequency response of all speakers was periodically measured with an ultrasonic microphone (Sokolich Ultrasonic Probe Microphone System). Speaker output was relatively flat (± 3 dB) across the 5–30 kHz range for the duration of the experiments. The possibility of bats using any potential variation in intensity from speaker to speaker to identify the sound source was addressed by randomizing the intensity on each trial, between 60 and 70 dB SPL, measured 10 cm away from the speakers.

Another potential cue that the bats may have used to their advantage in this task was the experimenter placing rewards in preparation for the next trial. To ensure bats could not use visual information from our reward placement, they were placed, or placed themselves, in their starting cage with a barrier in front of their exit while worms were being placed. In addition, the experimenter intentionally replaced the dummy clay worms at multiple speakers before each trial. This ensured that ‘reward placement sounds’ were present from multiple locations before each trial.

Data were obtained for 200 ms BBN 5-30 kHz, high-pass (HP) noise 20-30 kHz, and low-pass (LP) noise 5-20 kHz. Noise was filtered in SASLab Pro (Avisoft Bioacoustics, Glienicke/Nordbahn, Germany) and passed through an amplifier (LP-2020TI, Lepai, San Francisco, CA) and speaker selector box. Sounds were presented pseudo-randomly from different locations, up to a maximum of 25 trials per day per bat, to maintain motivation for the bats to participate on consecutive days. Data collection was considered complete when bats had localized each stimulus 15 times at every speaker location (495 trials).

### Head Orientation Measurements

All trials were video recorded to ensure head orientation towards the midline speaker array when the sound was presented. We randomly picked 60% of the trials to determine head orientation distribution. We assumed this would reflect the distribution present in the entire data set. To find the video frame corresponding to the moment of sound onset, the stimulus was also sent into the microphone input of the camera, such that the only sound present in these video files were the stimuli themselves. The resulting audio was extracted from these video files, and a custom Matlab script was used to extract the time points of sound onset from these audio files. Time points were then converted back to frame numbers, and these frames were manually examined in the video files. A protractor tool was used to determine the angle of the bat’s head relative to the midline speaker. The front of the box was aligned perpendicular to the midline and therefore served as consistent feature for alignment of the frame to the midline speaker. The protractor was aligned with this perpendicular plane and its swivel point was positioned on the center of the region between the base of each of the bats’ ears. One end of the protractor would then be turned to intersect the nose of the bat. The corresponding angle from the midline, or the vertical head orientation, was simply the absolute value of a subtraction of this protractor reading from 270 degrees. Forward-facing head position was encouraged by 1) not starting trials in which bats exited the box with extreme head-angles (e.g. looking straight up or down) and 2) by tapping the center speaker before removing the barrier to let bats exit.

## Data analysis and statistical methods

Sound localization accuracy was quantified as the mean response speaker minus the target speaker. In this way, perfect accuracy would give a mean of 0 at each speaker. We analyzed this further after normalization, in which each bat’s LP and HP response means were divided by its BBN response mean (Table 2). Percent correct data was calculated as the percentage of correct responses. Precision was calculated as the standard error of response. Here, standard error would be close to 0 if the response speaker was consistent, irrespective of accuracy. Each value was calculated for each speaker location, for every stimulus type, for each bat. These were all compared with Two-Way ANOVA statistical tests (calculated in Matlab 2023, Mathworks) to determine the effect of each factor: speaker and stimulus. All post-hoc analyses are reported as Student’s *t* test p and Cohen’s d.

## Acknowledgment

We thank the members of the Razak lab for valuable discussions as well as assistance with field work.

## Author Contributions

**KED:** Validation, formal analysis, investigation, resources, data curation, writing – original draft, writing – review & editing, visualization **DB:** Conceptualization, methodology, software, resources, writing – review & editing, supervision **SB:** Methodology, software, validation, investigation, resources, data curation, writing – review & editing, visualization, **KAR:** Conceptualization, methodology, resources, writing – review & editing, supervision, project administration, funding acquisition

## Data Availability

Data will be made available upon request.

